# In vivo spatiotemporal reprogramming of solid tumors for targeted CAR-T therapy

**DOI:** 10.64898/2026.12.10.773015

**Authors:** Jiaxin Cui, Xi Yu, Yuxuan Wang, Jing Hu, Tianze Guo, Peixiang He, Yunjia Qu, Xue Dong, Yiming Zhang, Chi Woo Yoon, Zhou Yuan, Mishel Tsoy, Zilin Zhang, Linshan Zhu, Yixuan Huang, Ziliang Huang, Zhuohang Wu, Ishwar Puri, Longwei Liu, Yingxiao Wang, Bingfei Yu

## Abstract

Chimeric antigen receptor (CAR) T-cell therapy has transformed the treatment of hematological malignancies, yet solid tumors remain difficult to treat due to on-target off-tumor toxicity and heterogeneous antigen expression. Recent efforts to reprogram solid tumors to express synthetic neoantigens enable targeted CAR-T killing and tumor clearance. However, *in vivo* delivery of synthetic circuits to native solid tumors remains unsolved. Here, we developed BEACON, a dual-gated immunotherapy platform that couples engineered tumor-targeted viral delivery (ENTER) with focused ultrasound (FUS) mediated spatiotemporal control of neoantigen expression. Systemically administered ENTER viral particles selectively deliver FUS-responsive truncated CD19 (tCD19) cassette into target tumor cells, establishing a spatiotemporal AND-gate. Local FUS stimulation induces surface tCD19 at tumor site, priming local CD19-sensing synNotch CAR-T cells to induce an expression of CAR directed against a native tumor-associated antigen. Reprogrammed tumor cells hence can act as "training centers," where ∼10% targeted transduction drives substantial tumor clearance. We validated that BEACON could achieve highly specific tumor-targeted gene delivery, robust FUS-inducible neoantigen expression, and potent anti-tumor efficacy in 2D cell culture, 3D prostate tumor spheroids, and human prostate tumor xenografts in mouse models. By bridging targeted viral engineering and noninvasive ultrasound control, BEACON provides a modular and translatable strategy for precision solid tumor CAR-T therapy.

## Introduction

Chimeric antigen receptor (CAR) T cell therapy has emerged as a revolutionary approach for treating hematologic malignancies, with remarkable clinical successes in leukemias and lymphomas. However, translating this success to solid tumors has proven significantly more challenging due to on-target off-tumor (OTOT) cytotoxicity (Chakravarti & Wong, 2015; Morgan et al., 2010). To enhance specificity and reduce on-target off-tumor cytotoxicity, synthetic biology tools have been used to control CAR activation, such as inducible CAR (FUS-CAR, LiCAR, ON-switch CAR) and logic-gated CARs (synNotch AND-Gate CAR, split CAR, iCAR) (Wu et al., 2021; Abedi et al., 2020; Huang et al., 2020; Wu et al., 2015; Wu et al., 2022; Roybal et al., 2016; Kloss et al., 2012; Fedorov et al., 2013; Hamieh et al., 2023). However, these approaches still depend on identifying antigen combinations that distinguish heterogeneous tumors from healthy tissues (Flugel et al., 2022; Kloss et al., 2012; Fedorov et al., 2013).

More recent approaches mitigate this issue by artificially presenting a tumor-specific, orthogonal neoantigen on solid tumor for CAR to recognize (Guo et al., 2026; Yoon et al., 2025; Park et al., 2020). These strategies require a delivery vehicle that can restrict orthogonal-antigen expression to the intended tumor *in vivo*. Systemic viral delivery platforms face distinct trade-offs. Adeno-associated virus (AAV) has been widely used as a delivery vehicle in gene therapy due to its non-pathogenicity, low immunogenicity, and wide range of tropisms (Wang et al., 2024). However, AAV has several limitations for tumor delivery such as lack of cell-specific targeting, small cargo size, and diluted gene expression in a rapidly dividing tumor (Aalipour et al., 2026). Conversely, although oncolytic viruses (OVs) can target tumor cells with high intrinsic specificity, they generally require direct intratumoral injection to achieve therapeutic efficacy and rely on acute lytic cell death, rendering gene expression transient as transduced host cells are rapidly destroyed before sustained synthetic circuit execution can take place (Park et al., 2020). Targeted lentiviral vectors offer a complementary approach. We and others have engineered mutant vesicular stomatitis virus G proteins (VSV-G) that completely abolish binding to their universal native receptor (LDL receptor, LDLR) while retaining pH-dependent membrane fusion machinery, enabling antibody single-chain variable fragments (scFvs) displayed on the viral envelope to direct cell-type-specific and receptor-guided entry for targeted delivery (Yu et al., 2022; Dobson et al., 2022; Hamilton et al., 2024). Notably, while receptor-targeted viral entry can deliver synthetic neoantigen cassettes to tumor cells, expanding this technology to target native solid tumors *in vivo* remains challenging, as viral targeting alone remains vulnerable to off-target transduction in healthy tissues like liver, highlighting the urgent need for multi-layered spatial gating during systemic delivery.

To provide an orthogonal layer of spatial control over targeted gene delivery, physical actuation methods, such as focused ultrasound (FUS) or light-inducible switches, offer a noninvasive means to spatiotemporally constrain transgene expression within solid tumors (Wu et al., 2021; Huang et al., 2020; Wu et al., 2015; Yoon et al., 2025; Wang et al., 2010). Among physical modalities, FUS is uniquely suited for deep-tissue applications, transmitting acoustic energy noninvasively to generate precise, localized hyperthermia at focal tumor coordinates without damaging intervening healthy tissue (Wu et al., 2021; Tsien, 2003; Shung, 2005). When coupled with heat-inducible promoter circuits, FUS enables spatiotemporally constrained, repeatable, and tunable transgene expression *in vivo* (Liu et al., 2025; Miller et al., 2021; Deckers et al., 2009). Thus, combining receptor-targeted viral entry with localized physical actuation addresses the fundamental limitation of viral leakage: while receptor targeting restricts viral entry to specific cells, physical actuation restricts transgene activation strictly to target cells within the acoustic focal zone. This physical-biological synergy establishes a strict spatial AND-gate, ensuring that synthetic gene activation requires both molecular identity and physical energy at the tumor site.

Here, we present BEACON (**<u>B</u>**inary **<u>E</u>**ngineered CAR-T **<u>A</u>**ctivation via FUS-**<u>C</u>**ontrollable **<u>O</u>**rthogonal **<u>N</u>**eoantigen expression on targeted solid tumor), a spatiotemporal AND-gate platform that achieves systemic tumor-targeted viral delivery of a FUS-controlled neoantigen circuit, converting local physical actuation into sustained CAR-T responses selectively in tumor site. We engineered ENTER viral particles displaying a target-specific single-chain variable fragment (scFv) with an optimized hinge domain to selectively deliver a heat-responsive truncated CD19 (tCD19) neoantigen cassette into solid tumor cells. Application of noninvasive FUS stimulation strictly at the tumor site triggers localized cell-surface tCD19 display, which engages with anti-CD19 synNotch CAR-T cells to drive localized transcriptional induction of CAR against a native tumor-associated antigen (TAA) (Roybal et al., 2016). Importantly, because CAR induction is spatially constrained to the FUS-actuated tumor site, the TAA does not require absolute tumor-exclusivity, significantly expanding the targetable antigen space. These FUS activated tumor cells function as focal “training centers”, where synNotch activation within a minor transduced population equips CAR-T cells to recognize and eliminate surrounding non-transduced, TAA-expressing bystander tumor cells. By coupling systemic ENTER viral delivery and FUS spatial gating to a locally amplifying synNotch response, BEACON provides a modular framework to achieve cell therapy activation with high spatiotemporal resolution, enhanced safety, and robust efficacy in solid tumors.

## Results

### Design and optimization of PSMA ENTER for selective tumor-cell delivery

To generate a tumor-selective viral delivery module, we leveraged ENTER by engineering lentiviral particles with two key components on the viral envelope: 1) the scFv that targets the tumor-associated antigen (TAA) overexpressed on tumor cell surface and 2) the mutated VSV-G that ablates binding to low-density lipoprotein receptor (LDL-R), ubiquitously expressed in all mammals, while retaining viral fusogenic ability. We hypothesize that TAA-targeting ENTER can specifically target and deliver any synthetic gene under 8 kb length into TAA-expressing tumor cells while avoiding delivery into cells that do not express TAA (**Figure 1A**). As a model target, we selected prostate-specific membrane antigen (PSMA) that is upregulated in many types of prostate cancer (Hong et al., 2022). We hereby refer to the PSMA targeting lentivirus as PSMA ENTER for its use of the PSMA scFv to target PSMA-expressing prostate cancer cells and its capability in delivering gene into target cells.

**Figure 1.**
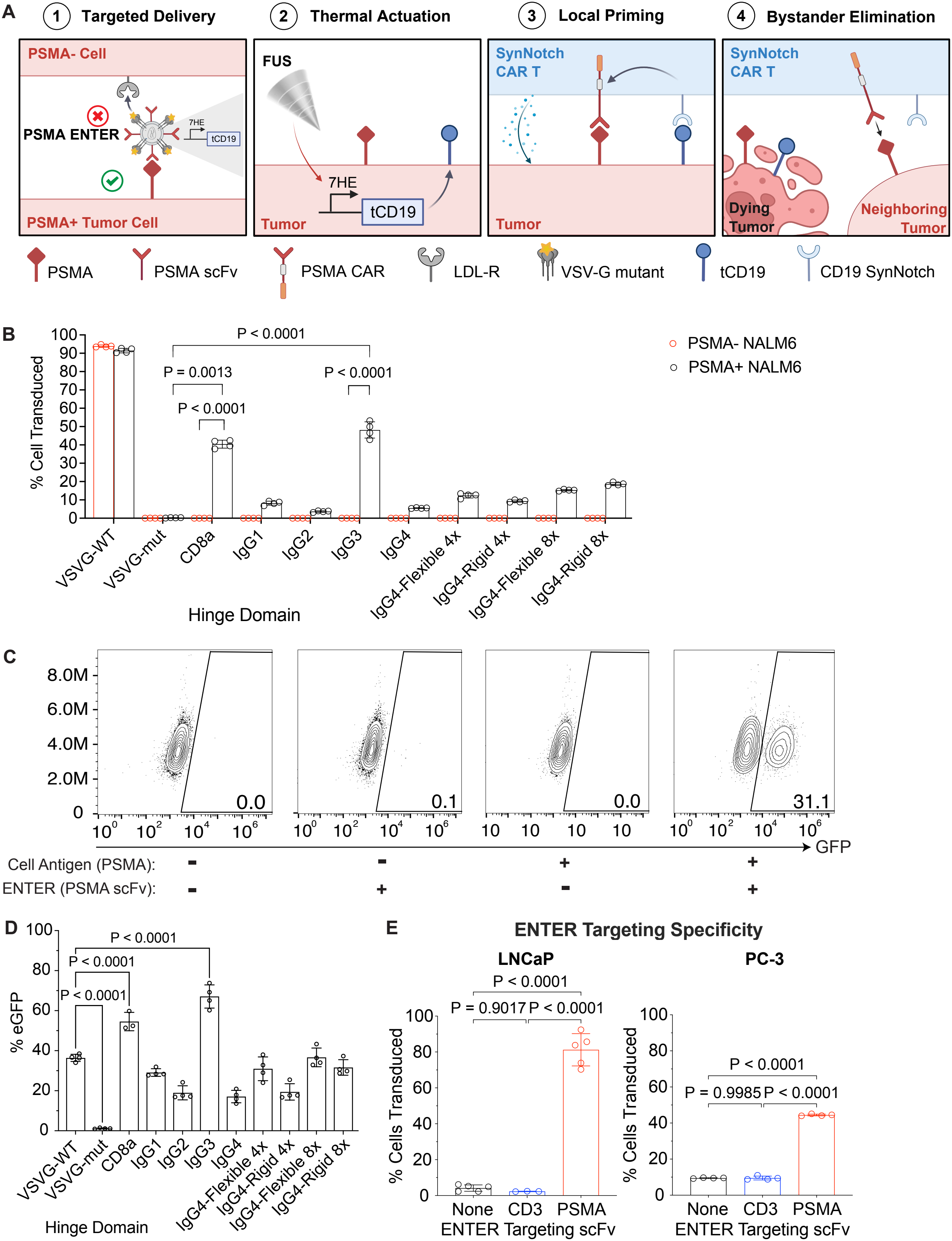
PSMA ENTER targets PSMA+ tumor with high specificity *in vitro*. (A) Schematic illustration of BEACON. 1) Targeted delivery: PSMA ENTER viral envelope was engineered with a PSMA scFv and a mutated VSV-G protein that abrogates the binding to LDL receptor, which is expressed on all mammalian cells. This restricts ENTER delivery to only target tumor cells expressing PSMA. PSMA ENTER delivers FUS-inducible truncated CD19 (truncated intracellular domain, tCD19) to PSMA+ tumor via PSMA ENTER engagement with the PSMA antigen expressed on prostate cancer cell. 2) Thermal actuation: The thermal energy from FUS triggers the transient transcription and surface display of the synthetic antigen tCD19. 3) Local priming: SynNotch CAR-T cells equipped with the anti-CD19 synNotch receptor recognize and bind to FUS-induced tCD19, triggering downstream signaling in synNotch CAR-T cells to express PSMA CAR. 4) Bystander elimination: The synNotch CAR-T cells then engage and kill any PSMA+ tumor cells in the local region, even those that do not display tCD19, until the effect of FUS stimulation fades. (B) Flow cytometry data of PSMA ENTER with varying hinge domains that connects the PSMA scFv to the viral envelope to optimize ENTER targeting specificity. Percent of cell population transduced (y-axis) by PSMA ENTER with defined hinge domains (x-axis) were measured in NALM6 with (black) or without (red) PSMA antigen expression. All groups display the mutated VSV-G, except the wild-type (VSVG-WT) group which displays wild type VSV-G. The VSVG-mut group does not display PSMA scFv. N = 4. Error bars, Mean ± SD, two-way ANOVA. (C) Representative flow cytometric images of PSMA ENTER targeting specificity with the CD8a hinge domain, illustrating that gene delivery only occurs when: 1) ENTER has a targeting epitope (e.g. PSMA scFv) and 2) tumor expresses the targeting antigen (e.g. PSMA). (D) Flow cytometry data illustrating PSMA ENTER delivery efficiency in prostate cancer cell line LNCaP. Percent of cell population transduced (y-axis) by ENTER with defined hinge domains (x-axis) were measured in LNCaP. N = 4. Error bars, Mean ± SD, one-way ANOVA. (E) Flow cytometry data illustrating PSMA ENTER targeting specificity in prostate cancer cell lines PC-3 and LNCaP. We used CD3 scFv as an mis-matching scFv on ENTER to show that scFv is the sole mechanism for ENTER cellular uptake. Percent of cell population transduced (y-axis) by ENTER with PSMA scFv (red), CD3 scFv (blue), and no targeting scFv (black) (x-axis) were measured in PSMA+ PC-3 and LNCaP cell lines. All ENTER display mutated VSV-G on lentiviral surface. N = 5 for LNCaP and N = 4 for PC-3. Error bars, Mean ± SD, one-way ANOVA.

To optimize targeting specificity and viral entry efficiency, we screened a panel of hinge domains derived from CD8 co-receptor and the immunoglobulin superfamily (**Figure S1**). We also explored various combinations of flexible or rigid linkers to the IgG4 hinge domain to enhance delivery efficacy. While all hinge domain groups show minimal PSMA ENTER off-targeting to PSMA- NALM6 cells, CD8a and IgG3 hinge domains exhibited high transduction efficiency in PSMA+ NALM6 cells (**Figure 1B-C**). We validated these findings in prostate cancer cell line LNCaP, which expresses endogenous PSMA, confirming that CD8a and IgG3 hinge domains conferred optimal viral entry (**Figure 1D**). We expanded ENTER to target other TAAs, such as HER2 and MSLN, and found that targeted ENTER particles maintained strict antigen dependence and high delivery efficiency across different target receptors (**Figure S2**). Notably, CD8a hinge domain yielded the most consistent performance across all tested targets, exhibiting near 0% delivery to TAA- cells and approximately 70% delivery efficiency to TAA+ cells (**Figure 1B,1D,S2**). Thus, CD8a hinge domain was selected for downstream ENTER viral particle experiments.

To validate that ENTER’s cell entry mechanism relies only on the binding of ENTER targeting scFv to TAA on tumor, we compared the gene delivery efficiency of PSMA ENTER, mutated VSV-G lentivirus, and a CD3 ENTER serving as a mis-matching targeting epitope in prostate cancer cell lines LNCaP and engineered PSMA+ PC-3. In both prostate cancer cell lines, only PSMA ENTER delivered significant amount of functional synthetic gene into cells compared to the control groups with no scFv or with mismatching CD3 scFv, suggesting that envelope-displayed cognate scFv binding rather than non-specific endocytosis or general viral particle exposure drives cellular entry. (**Figure 1E**).

### BEACON demonstrates high neoantigen inducibility and strong synNotch CAR-T killing *in vitro*

We next investigated the FUS inducibility of the CAR inducer *in vitro*. We selected truncated CD19 (tCD19) as our CAR inducer due to its clinical compatibility and solid tumor orthogonality (Brown et al., 2016). To examine tCD19 expression kinetics after thermal stimulation, we heated PC-3 and LNCaP cells treated with PSMA ENTER at 43°C for 15 minutes and monitored tCD19 surface expression level over a time span of 60 hours. Induced tCD19 expression peaked at 9 to12 hours and 18 hours post-heat shock in LNCaP and PSMA+ PC-3 cells, correspondingly (**Figure 2A**). tCD19 expression remained stable for to 42 to 48 hours in LNCaP and PSMA+ PC-3 cells (**Figure 2A**). These kinetics indicate that a single 15-minute thermal pulse at 43°C provides a sustained 2-day window of synthetic antigen display potentially driving localized CAR-T cell activation (**Figure 1A**).

**Figure 2.**
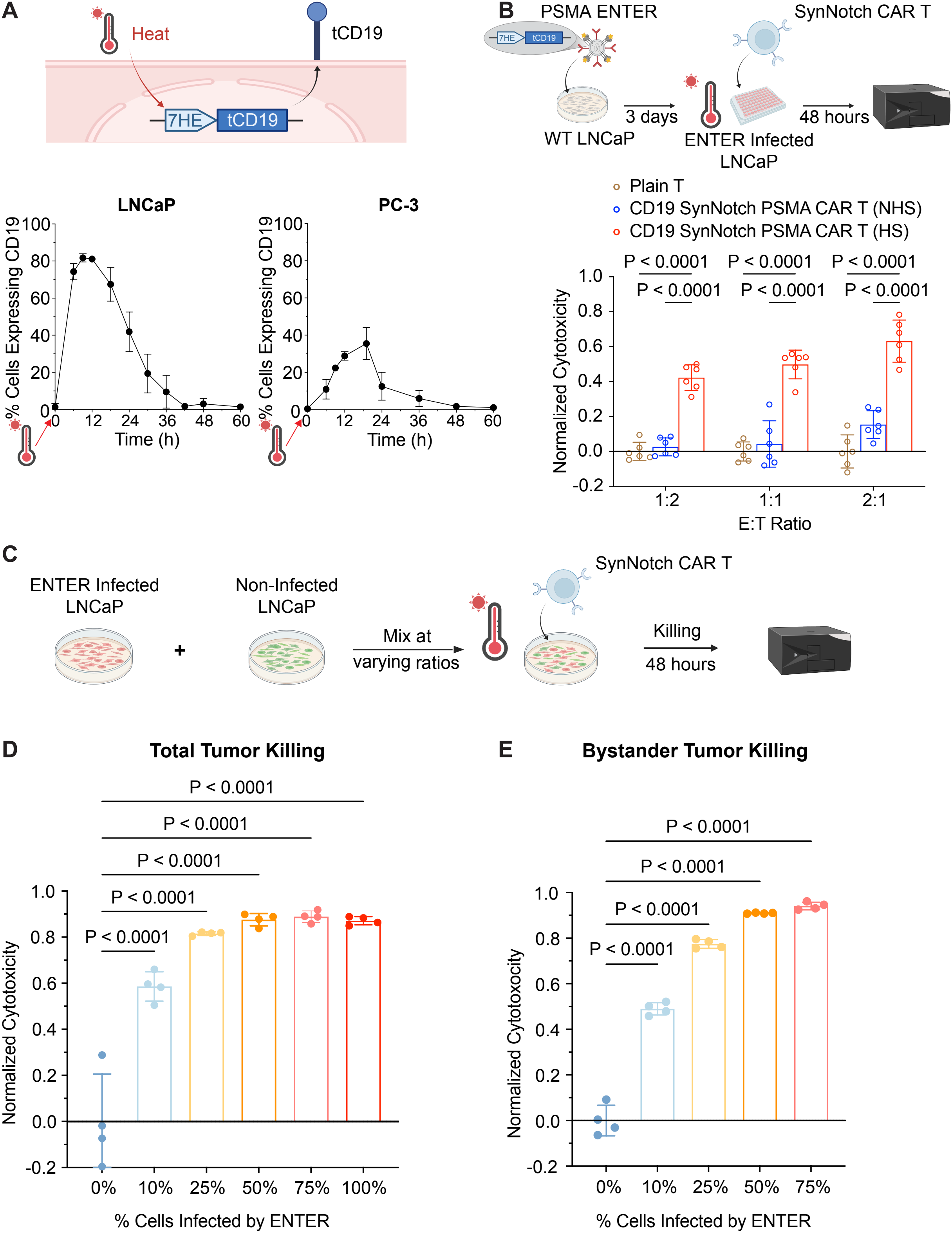
Prostate cancer cells treated with PSMA ENTER achieves high induction efficiency and high tumor killing efficacy by synNotch CAR-T cells post-heat shock treatment. (A) Schematic illustration and experimental kinetics of heat-induced truncated CD19 (tCD19) expression on PSMA+ PC-3 and LNCaP cells after heat shock treatment at t = 0. Tumor cells were heated at 43°C for 15 minutes. Inducibility was assess through cell surface staining. N ≥ 3 for both groups. Error bars, Mean ± SD. (B) Experimental schematic illustration and quantification of relative number of PSMA ENTER treated LNCaP tumor cells killed 48 hours post-co-culture with different T cell treatment groups at varying effector-to-tumor (E:T) ratios. N = 6. Error bars, Mean ± SD, two-way ANOVA. (C) Schematic illustration of the experimental setup used to determine tumor training center efficacy in LNCaP at designated ENTER infected vs non-infected cell ratios. (D) Quantification of relative number of total LNCaP tumor cells killed 48 hours post-co-culture with anti-CD19 synNotch PSMA CAR-T cells at E:T = 1:1 for each percentage of ENTER+ LNCaP tumor group. N = 4. Error bars, Mean ± SD, one-way ANOVA. (E) Quantification of relative number of ENTER- (bystander) LNCaP tumor cells killed 48 hours post-co-culture with anti-CD19 synNotch PSMA CAR-T cells at E:T = 1:1 for each percentage of ENTER+ LNCaP tumor group. N = 4. Error bars, Mean ± SD, one-way ANOVA.

Having established inducibility, we then examined the killing efficacy of tCD19 induced anti-CD19 synNotch PSMA CAR-T cells on LNCaP *in vitro*. We pre-engineered LNCaP tumor cells with FUS-inducible tCD19 and co-cultured them with synNotch CAR-T cells to examine the maximum achievable killing efficiency with PSMA ENTER and heat shock treatments. The heat shocked groups achieved significantly higher killing compared to the control and non-heat shock groups (**Figure S3**). We then replaced the pre-engineered LNCaP cells with wild-type LNCaP tumor cells and treated them with PSMA ENTER (**Figure 2B**). The delivery efficiency of PSMA ENTER is determined to be 53.2% by flow cytometry (**Figure S4**). The tumor is then heated and co-cultured with synNotch CAR-T cells (**Figure 2B**). After 48 hours of tumor-T cell co-culture, BEACON with heat shock still achieved significant LNCaP tumor elimination at effector-to-tumor (E:T) ratios of 1:2, 1:1, and 2:1, correspondingly (**Figure 2B**).

To determine the minimum viral transduction threshold required for tumor clearance, we performed bystander killing assays by mixing ENTER-infected LNCaP cells and non-transduced wild-type LNCaP cells at varying ratios (**Figure 2C**). Following hyperthermia and synNotch CAR-T cell co-culture, transducing as few as 10% of tumor cells resulted in at least 50% total tumor elimination after 48 hours, which included the clearance of equivalent ratio of non-transduced bystander cells (**Figure 2D-E**). These results suggest once primed by FUS-induced tCD19 display, activated synNotch CAR-T cells continuously engage and destroy neighboring PSMA+ tumor cells regardless of whether those bystander cells carry the tCD19 vector. This finding indicates that a lower PSMA ENTER dosage is sufficient to achieve significant level of tumor elimination. We named this phenomenon the CAR-T cell “training center” (Yoon et al., 2025).

Briefly, BEACON’s “training center” mechanism can be broken down into four steps as shown in **Figure 1A**. 1) Targeted delivery: PSMA ENTER detects the prostate-specific membrane antigen (PSMA) overexpressed on prostate cancer cells and delivers the FUS-inducible synthetic gene tCD19 into prostate cancer cell. 2) Thermal actuation: The thermal energy from FUS serves as a switch that “turns on” the transcription of ENTER delivered FUS-responsive synthetic gene that otherwise remains silenced. Upon FUS stimulation, tCD19, which serves as anti-CD19 synNotch CAR-T cell activator, is transiently transcribed and displayed onto the cell surface, achieving spatiotemporal control of synthetic antigen surface expression. 3) Local priming: SynNotch CAR T cells equipped with the anti-CD19 synNotch receptor recognize and bind to FUS-induced tCD19, triggering downstream signaling to express PSMA CAR and becomes activated upon PSMA CAR engagement with PSMA antigen expressed on prostate cancer cell. 4) Bystander elimination: The activated CAR T cells then engage and kill tumor cells expressing PSMA, even those not displaying the CAR activator, until the effect of FUS stimulation fades. This localized priming approach can allow the elimination of local tumor cells regardless of engineered by ENTER, while avoiding the off-tumor toxicity of constitutive PSMA CAR T cells which may attack normal tissues in small intestine and kidneys expressing PSMA (Uhlén et al., 2015).

### BEACON achieves specific transduction and effective tumor clearance *ex vivo*

To test whether this activity extends beyond monolayer culture and mimic the *in vivo* tumor structure more closely, we engineered three-dimensional (3D) prostate carcinoma-derived LNCaP spheroids as an *ex vivo* prostate cancer tumor model to examine targeting specificity, PSMA ENTER infiltration, and heat-induced synNotch CAR-T cell killing efficacy (Gupta et al., 2020). LNCaP spheroids were made with green fluorescence protein (GFP) as a viability marker (**Figure 3A**). We validated the targeting specificity of PSMA ENTER in LNCaP spheroids using the mutated VSV-G lentivirus (VSVG-mut) as a negative control (**Figure 3B**). We then characterized the gene delivery efficacy and depth penetration of either PSMA ENTER or VSVG-mut ENTER in LNCaP spheroids at varying dosages (**Figure 3C-D**). We found that the optimal dosage of PSMA ENTER is an MOI of 0.9 where gene delivery efficiency and off-targeting are balanced. We also observed that the PSMA ENTER viral particle infiltration into the spheroid core correlated positively with the viral dosage (**Figure 3C**).

**Figure 3.**
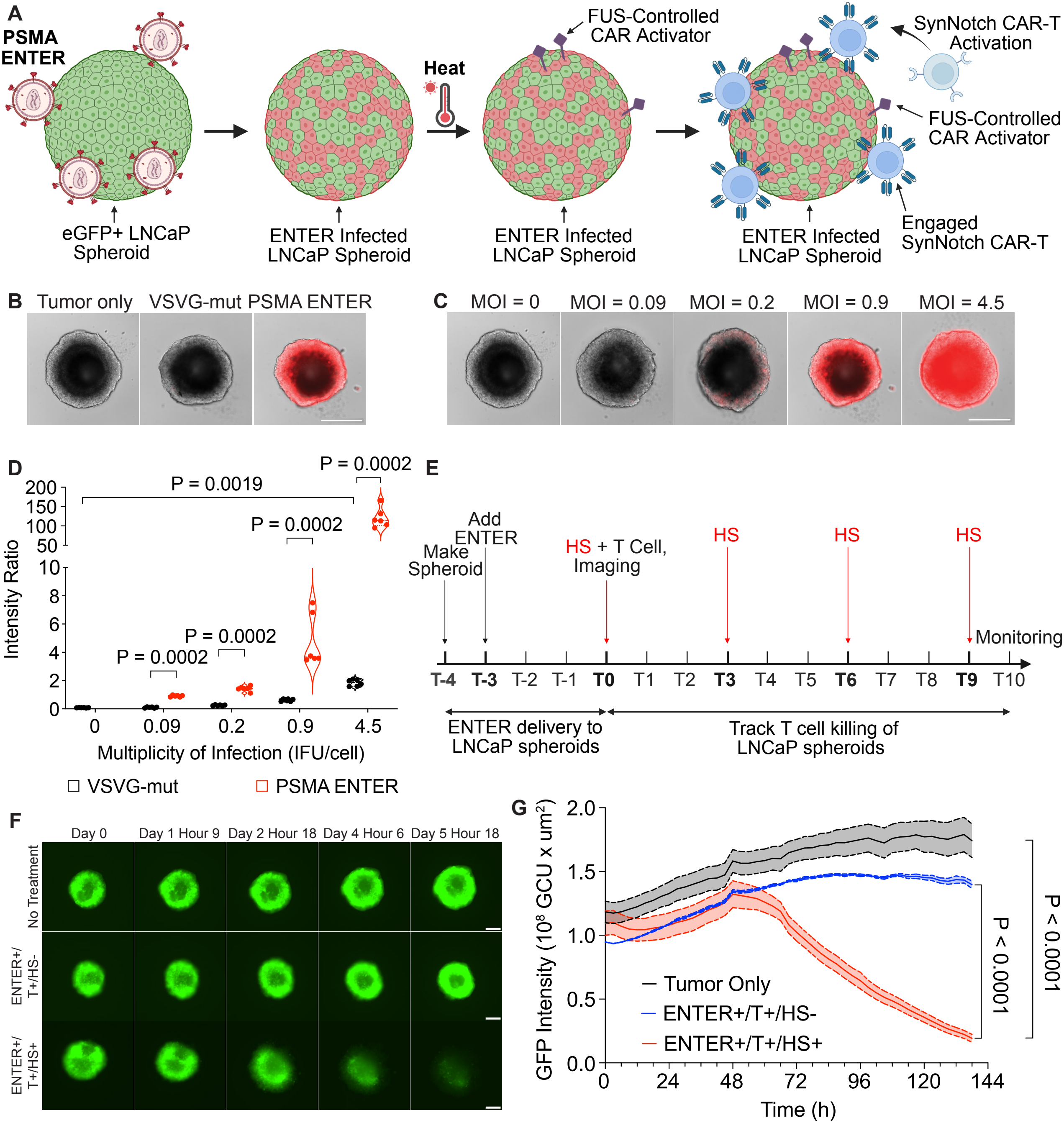
PSMA ENTER achieves high targeting specificity and high tumor killing efficacy in *ex vivo* 3D LNCaP spheroid model. (A) Schematic illustration of the mechanism of our system using 3D LNCaP spheroids (green, eGFP+) as a simplified solid tumor model *ex vivo*. PSMA ENTER (red, mCherry+) delivers FUS-controlled tCD19 into tumor. Upon heat shock stimulation, tCD19 (purple antigen) will be expressed on the tumor, leading to the activation and engagement of synNotch CAR-T cells (blue) in the local tumor region. The tumor is then eliminated by the activated synNotch CAR-T cells (blue with navy scFv). (B) Representative fluorescence images illustrating PSMA ENTER (red, mCherry+) targeting specificity on LNCaP spheroids. VSVG-mut ENTER without a targeting scFv is used as a negatively control. Scale bar = 200 um. (C) Representative fluorescent images illustrating the dosage dependency of PSMA ENTER delivery efficiency and penetration depth on LNCaP spheroids. Scale bar = 200 um. (D) Quantification of gene delivery efficiency to LNCaP spheroids by PSMA ENTER (experimental) or VSVG-mut (control) at varying ENTER dosages. Delivery efficiency quantified with intensity ratio (y-axis), defined as the MFI of ENTER normalized to the MFI of the LNCaP spheroid for each spheroid. N = 6. Error bars, Mean ± SEM, two-way ANOVA. (E) Timeline of experimental procedures to determine the killing efficacy of BEACON *ex vivo*. (F) Representative fluorescent images showing LNCaP spheroid (green, GFP+) viability under various treatment conditions as labeled in figure. ENTER, PSMA ENTER. T, anti-CD19 synNotch PSMA CAR-T cell. HS, heat shock. Scale bar = 200 um. (G) Quantification of the spheroid total integrated fluorescence intensity in the representative images shown in (F), based on GFP fluorescence. From top to bottom, N = 3 for no treatment group and ENTER+/T+/HS- group, N = 5 for BEACON (ENTER+/T+/HS+) group. Error bars, mean ± SEM, two-way ANOVA.

We next tested whether this selective delivery supported BEACON-mediated killing *ex vivo*. GFP+ LNCaP spheroids were treated with PSMA ENTER, heat shock, and synNotch CAR-T cells (**Figure 3E**). GFP fluorescence signal from LNCaP spheroids was monitored to determine spheroid viability over time with treatment. The experimental group with BEACON showed a significant decline in spheroid viability over time whereas the group with BEACON minus heat shock treatment exhibited no significant difference to the no treatment control group (**Figure 3F-G, S5, Supplementary Videos 1-3**). Together, these results indicate that BEACON is a robust yet tightly controlled system capable of high therapeutical efficacy and low off-targeting effect *ex vivo*.

### BEACON robustly eliminates prostate tumor *in vivo*

Finally, we evaluated the targeting specificity, thermal control, and therapeutic efficiency of BEACON *in vivo* using human tumor xenograft mouse model. To validate the physical gating *in vivo*, we first evaluated FUS thermal responsiveness in mouse tumor models with tumor cells pre-engineered with FUS controllable luciferase reporter. Local FUS-induced hyperthermia at the tumor site effectively stimulated heat-responsive transgene expression in vivo, leading to an average 4-fold increase in reporter induction compared to no FUS control (**Figure S6**). With evidence indicating FUS is sufficient to stimulate inducible gene expression in tumor *in vivo*, we then proceeded to test our system by intratumoral delivery of PSMA ENTER and synNotch CAR-T cells to maximize delivery and T cell homing efficiency (**Figure S7A**). Direct intratumoral co-administration of PSMA ENTER and anti-CD19 synNotch CAR-T cells followed by local FUS stimulation resulted in significant tumor growth suppression while the tumor in the no FUS group grew exponentially (**Figure S7B-C**).

We next asked whether BEACON retained anti-tumor activity under fully systemic delivery conditions. We first confirmed that PSMA ENTER maintains strict receptor-guided tropism during systemic circulation using a dual-xenograft bilateral mouse model bearing a PSMA+ NALM6 tumor on one hindlimb and a wild-type PSMA- NALM6 tumor on the contralateral hindlimb (**Figure 4A**). Systemic intraperitoneal (i.p.) administration of firefly luciferase-encoding PSMA ENTER yielded robust transgene expression in PSMA+ tumors relative to PSMA- controls starting 4 days post-injection, with target selectivity persisting for at least 10 days (**Figure 4B–C**). Next, we tested whether systemic ENTER delivery coupled with circulating synNotch CAR-T cells and local FUS induction could achieve complete therapeutic tumor clearance (**Figure 4D**). We subcutaneously inoculated firefly luciferase-expressing LNCaP into mouse hindlimb, intraperitoneally injected PSMA ENTER, intravenously injected synNotch CAR-T cells via the tail vein, and stimulated LNCaP tumor locally with FUS (**Figure 4D**). IVIS imaging and caliper measurements demonstrated significant and sustained tumor elimination and long term survival in FUS treated mice compared to the no FUS group which exhibited uncontrolled tumor growth (**Figure 4E-G, S8**).

**Figure 4.**
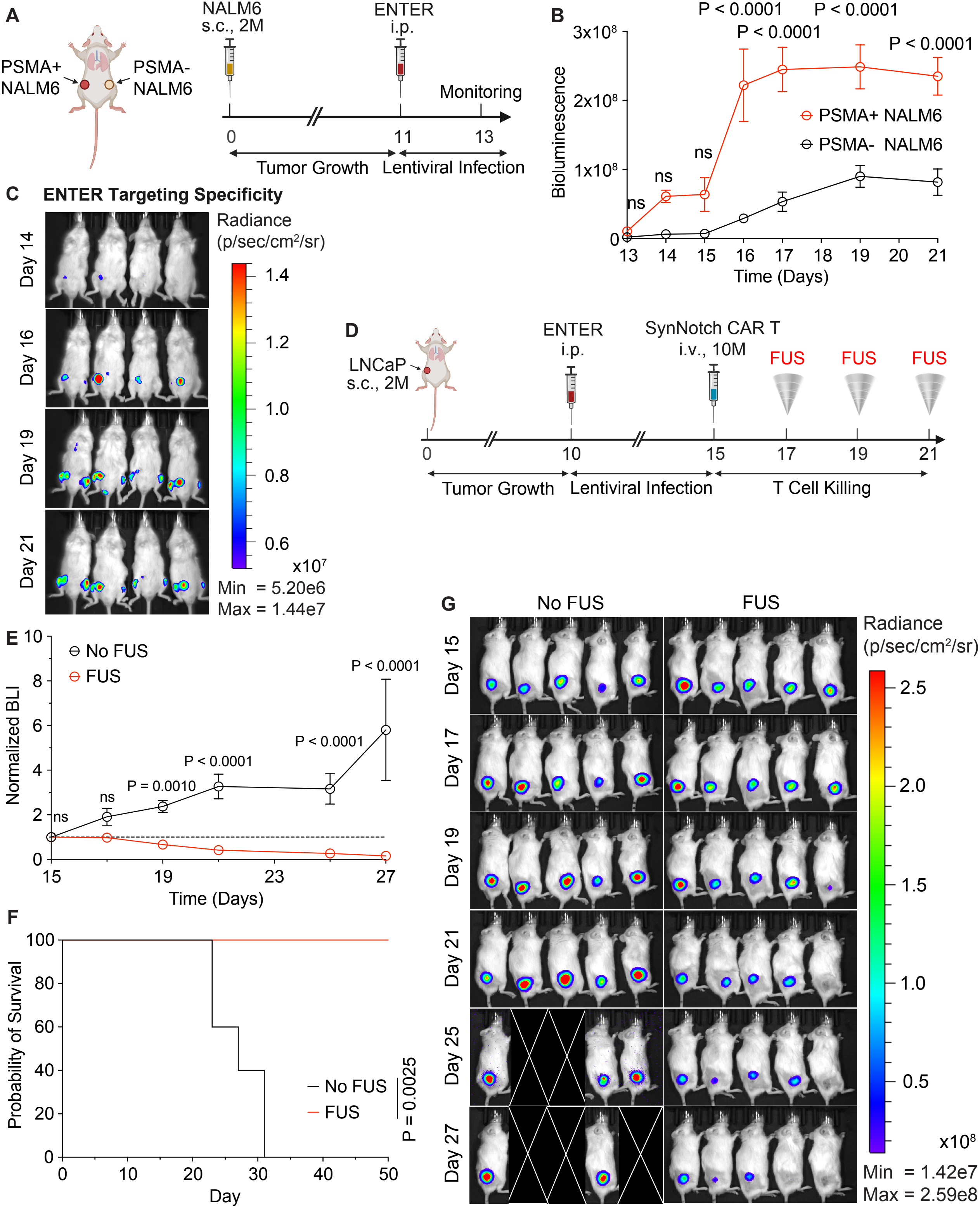
PSMA ENTER achieves high targeting specificity and high tumor killing efficacy in *in vivo* mouse model. (A) Experimental schematic and timeline for determining PSMA ENTER targeting specificity in NSG mice. Wild-type (PSMA-) NALM6 and PSMA+ NALM6 expressing Renilla luciferase were subcutaneously engrafted into the left and right hindlimbs of NSG mice, followed by intraperitoneal administration of PSMA ENTER carrying firefly luciferase gene, to assess PSMA ENTER targeting specificity *in vivo*. (B-C) PSMA ENTER targeting specificity assessed by IVIS. Representative bioluminescence images (C) showing ENTER signal distribution over time and the quantification of ENTER signal intensity (B) in ENTER-treated NSG mice. N=4. Error bars, mean ± SEM, two-way ANOVA. (D) Experimental schematic and timeline for evaluating BEACON killing efficacy in NSG mice. LNCaP expressing firefly luciferase was subcutaneously engrafted into NSG mice, followed by intraperitoneal administration of PSMA ENTER carrying FUS-inducible tCD19, tail vein injection of anti-CD19 synNotch PSMA CAR-T cells, and 3-times localized FUS stimulation at the tumor site to assess *in vivo* killing efficacy. FUS stimulations were performed directly at the tumor site at 43°C for 15 minutes. (E) Tumor growth in the systemic delivery prostate cancer model measured by bioluminescence imaging (E), and its representative images (G) for NSG mice in different treatment groups. N=5. Error bars, mean ± SEM, two-way ANOVA. (F) Survival status of FUS-treated versus non-treated mice monitored over 50 days. N=5. Error bars, mean ± SEM. (G) Representative bioluminescence images showing tumor growth in the systemic delivery prostate cancer model.

Flow cytometry analysis of tumor-infiltrating lymphocytes (TILSs) from mouse tumor show that local FUS acoustic significantly increased intra-tumoral synNotch CAR-T cell accumulation (**Figure S9**). Furthermore, there were more effector memory T cells residing in the tumor tissue in the FUS treated group compared to the no FUS group, indicating more T cell activity and cytotoxicity in the FUS-stimulated tumor (**Figure S10**). These results demonstrate that local induction of tCD19 drives intra-tumoral synNotch CAR-T cell expansion, activation, and effector memory differentiation *in vivo*. Notably, one mouse in the FUS-treated group achieved complete tumor clearance before the third FUS stimulation (**Figure 4E**). TIL phenotypic profiling of this early responder showed a predominantly terminally differentiated effector phenotype, reflecting rapid tumor clearing (**Figure S10**). Together, these results demonstrate that BEACON couples systemic administration of targeted viral delivery and noninvasive physical gating to drive localized immune activation and robust solid tumor clearance.

## Discussion

Despite remarkable success in hematological cancers, CAR-T cell therapy for solid tumors is hindered by two major barriers: dose-limiting off-target toxicities and suboptimal local immune stimulation. Here, we developed BEACON, a modular, dual-layered spatiotemporal control platform that combines tumor-selective viral gene delivery via engineered lentiviral vectors (ENTER) with noninvasive focused ultrasound (FUS)-actuated synNotch CAR-T cell activation. By decoupling initial CAR-T cell activation from native tumor antigen recognition and gating it through a physically inducible and localized synthetic neoantigen (tCD19), BEACON achieves highly potent and spatially restricted tumor clearance while minimizing off-tumor toxicity.

A foundational advance of the BEACON platform is its transition from traditional gene therapy of direct tumor-killing circuit delivery that requires 100% tumor transduction toward a localized immune-priming strategy that requires only fractional tumor transduction (Ascic et al., 2024; Park et al., 2020; Jian et al., 2026). In solid tumors, achieving 100% transduction is practically impossible due to dense extracellular matrix, high interstitial fluid pressure, and heterogeneous vascular perfusion (Wang & Yuan, 2006; Lei et al., 2026; Smith et al., 2011). Instead of attempting to transduce every malignant cell, BEACON utilizes ENTER and FUS to transform a small population of tumor cells into an intra-tumoral immune “training center". Transducing as few as 10% of tumor cells is sufficient to prime circulating synNotch CAR-T cells locally, triggering local expression of CAR that engages non-transduced bystander tumor cells. This "prime-and-kill" mechanism re-engineers the tumor into an immune-boosting hub. This strategy can be widely applied beyond synthetic antigen presentation to deliver immunomodulatory payloads such as bispecific T-cell engagers, cytokines and chemokines, locally reprogramming the immunosuppressive tumor environment and boost anti-tumor immunity without systemic toxicities.

A key strength of BEACON is its multi-level modularity and dynamic tunability. The targeting domain of ENTER and the CAR scFv can be independently adapted to target distinct antigens across different solid malignancies, providing a versatile architecture to combat antigen heterogeneity and prevent antigen-loss escape. The FUS-controlled CAR inducer can be any surface protein orthogonal to the patient body at the time of CAR-T cell infusion, such as CD19, or neoantigens such as FITC linked to a transmembrane domain (Tran et al., 2025). In addition, as infused CAR-T cell can persist in the body for months to years, FUS thermal inputs can be modulated and applied periodically to re-challenge recurring or residual tumor burden without requiring repeated cell infusion (Muller & Inaba, 2023; Shiqi et al., 2023; Wittibschlager et al., 2023; Ikegawa et al., 2024; Cao et al., 2025). While lentiviral genomic integration carries theoretical risks of insertional mutagenesis, future translational iterations can adapt ENTER as integrase-deficient lentiviral vectors (IDLVs) or non-integrating protein-delivery vehicles (Nyberg et al., 2026; Hamilton et al., 2021; Yáñez-Muñoz et al., 2006; Kymäläinen et al., 2014).

Despite these compelling advantages, several technical and biological limitations must be addressed to facilitate the translational development of BEACON. While our proof-of-concept utilized PSMA as a single target epitope for both ENTER viral entry and CAR cytotoxicity, solid tumors frequently exhibit marked inter- and intra-tumoral antigen heterogeneity. In clinical settings, tumor cells that lose or downregulate the viral vector target antigen could escape viral transduction, motivating future effort in incorporating multi-valent or bispecific ENTER particles (e.g. co-targeting PSMA, PSCA, or STEAP1) to ensure comprehensive tumor coverage (Dorff et al., 2024; Bhatia et al., 2023). Furthermore, the immunogenicity of non-human viral envelope modifications, synthetic synNotch receptors, and synthetic neoantigens must be carefully evaluated to ensure durable antigen expression or long-term CAR-T cell persistence (Shirley et al., 2020; Blasi et al., 2020; Cheng et al., 2026; Zhu et al., 2022; Alban et al., 2024; Roerden et al., 2024).

In summary, BEACON establishes a versatile, spatiotemporally controlled therapeutic framework that decouples systemic cell and gene therapies from off-target toxicities. By redefining tumor-targeted therapy from a direct-kill strategy to a prime-and-kill strategy, BEACON provides a powerful paradigm for safe, modular, and effective immunotherapies against solid tumors. Beyond oncology, this spatiotemporal gating strategy can be broadly applied to treat other diseases such as autoimmune disorders or tissue fibrosis by delivering anti-inflammatory or regenerative payloads exclusively to ultrasound-targeted tissue niches.

## Method

### Molecular Cloning

Plasmids were constructed by Gibson Assembly (NEB, E2611L) or ClonExpress (Vazyme, C116-02). PCR was performed using synthesized primers (Integrated DNA Technologies) and Q5 DNA polymerase (NEB, M0491). The sequences of the constructed plasmids were verified by Sanger sequencing (Azenta). Plasmids used in this study and their corresponding templates are listed in Supplementary Table 1.

### Cell Culture

Lenti-X 293T cells (Takara Bio, 632180) were cultured in Dulbecco’s Modified Eagle Medium (DMEM) (Gibco, 11995115) with 10% fetal bovine serum (FBS) (Gibco, 10438026) and 1% penicillin-streptomycin (P/S) (Gibco, 15140122). NALM6 (ATCC, CRL-3273), PC-3 (ATCC, CRL-1435), and LNCaP (ATCC, CRL-1740) cells were cultured in Roswell Park Memorial Institute Medium (RPMI 1640) (Gibco, 22400105) with 10% FBS and 1% P/S. Primary human T cells were cultured in X-VIVO 15 (LONZA, 04-418Q) with 5% FBS, 1% P/S, 50μM 2-Mercaptoethanol (Gibco, 31350010), and 100 U/ml recombinant human IL-2 (PeproTech, 200-02). Cells were cultured at 37°C in a humidified 5% CO2 incubator.

### Lentivirus Production

The gene of interest (GOI) is co-transfected into Lenti-X cells (Clontech Laboratories, 632180) with 2nd generation lentiviral packaging plasmids pMD2.g and PsPax2 using the ProFection Mammalian Transfection System (Promega, E1200). Supernatant was collected 48 and 72 hours after transfection and filtered through 0.45um PES filters (Genesee Scientific, 25-246). The virus was further concentrated using either the Lenti-X concentrator (Takara Bio, 631231) or via ultracentrifugation at 120,000 xg for 2 hours at 4°C through 25% sucrose (Sigma-Aldrich, 84097) solution with 1M HEPES (Gibco, 15630-080) and 5M NaCl (Sigma-Aldrich, S9888-1KG) in DI water. Filtered through 0.22um PVDF filters (Genesse Scientific, 25-240).

For ENTER production, an engineered pMD2.g plasmid that contains a mutated, loss-of-function version of VSV-G (VSV-G mutant) and a tumor targeting scFv (PSMA, HER2, MSLN) was used during transfection. To evaluate the effect of hinge length and composition on viral display, tumor targeting scFv was fused to hinge domains from CD8α, human IgG1, IgG2, IgG3, or IgG4, followed by the platelet-derived growth factor receptor (PDGFR) transmembrane domain, and cloned upstream of P2A-VSV-G mutant on the engineered pMD2.g plasmid. ENTER physical titer was tested with p24 Rapid Titer Kit (Takara Bio, 631476). ENTER functional titer was tested with qPCR Lentivirus Titer Kit (abcam, ab289841).

### ENTER Infection Assay

For PSMA ENTER hinge domain optimization and targeting specificity assays, 10ul of concentrated PSMA ENTER was added to 0.2M NALM6 cells, either wild-type or engineered with constitutive PSMA antigen surface expression, in 48-well plate. 3 days later, GFP signal is measured using flow cytometry.

To evaluate targeting specificity of PSMA ENTER in prostate cancer cell lines, 2ul of concentrated viral particle (VSV-g mutant only, CD3 ENTER, PSMA ENTER) was added to 0.2M PC-3 cells, either wild-type or engineered with constitutive PSMA antigen surface expression, in 6-well plate. 0.2ul of concentrated viral particle (VSV-g mutant only, CD3 ENTER, PSMA ENTER) was added to 0.2M LNCaP cells, either wild-type or engineered with constitutive PSMA antigen surface expression, in 6-well plate.

To explore other ENTER targets, 1ul of concentrated HER2 or MSLN ENTER was added to 0.05M K562, either wild-type or engineered with constitutive surface expression of the corresponding antigen, in 96-well plate.

### Heat Shock of Cells In Vitro and Ex Vivo

0.2M PC-3 or LNCaP cells were cultured in 3 ml RPMI in 6-well plates. LNCaP spheroids were culture in µ-Plate 96 Well Square plates (ibidi, 89621). The plates were placed in a 45°C water bath for 30 minutes. The cell culture medium will reach 43°C after about 15 minutes in the water bath, so the effective heat shock time at 43°C is 15 minutes. After heat shock, the plates were placed back into the cell culture incubator.

### Human Primary T Cell Isolation and Transduction

Human peripheral blood mononuclear cells (PBMCs) were isolated from buffy coats obtained from the San Diego Blood Bank using lymphocyte separation medium (Corning, 25-072-CV). Primary human T cells were subsequently isolated from PBMCs using the Pan T Cell Isolation Kit (Miltenyi, 130-096-535) and activated with Dynabeads Human T-Expander CD3/CD28 (Gibco, 11141D) at a 1:1 or 2:1 cells-to-beads ratio. 48 hours after Dynabeads activation, T cells were seeded onto RetroNectin-coated plates (Takara Bio, T100B) and transduced with lentivirus at a multiplicity of infection (MOI) of 5-10 by spinoculation at 1,800 xg for 1 h at 32 °C. Dynabeads were removed 5 days after initial T cell activation, followed by fluorescence-activated cell sorting (FACS) (Sony SH800) with Alexa Fluor 647 AffiniPure F(ab’)₂ Fragment (Jackson ImmunoResearch, 712-606-150) staining following the manufacturer’s protocol. Sorted T cells were expanded for 7-15 days after activation and either cryopreserved or used for experiments, unless otherwise specified.

### In Vitro Heat Inducibility Assay

PSMA ENTER infected PC-3 or LNCaP were heated. Tumor cells were then stained with APC/Cyanine7 anti-human CD19 antibody (BioLegend, 302218) following the manufacturer’s protocol and detected via flow cytometry (BD Accuri C6). The FCS data were analyzed using FlowJo software (FlowJo V10).

### In Vitro T Cell Killing Assay

Fluc+ or Rluc+ LNCaP cells were seeded into 96-well plates. After LNCaP cells adhered to the plate, T cells were added to the tumor cells at different effector-to-tumor (E:T) ratios as stated for each experiment. The co-culture is then treated with or without heat shock. The killing efficiency was evaluated using either ONE-Glo Luciferase Assay System (Promega, E6110) or Dual-Luciferase Reporter Assay System (Promega, E1910) following the manufacturer’s instructions to quantify luminescence. The normalized cytotoxicity of sample X was calculated as 1 – (luminescence of X / luminescence of target cell only) / (luminescence of reference / luminescence of reference target cell only), where the reference is the plain T cell group for the synNotch T cell killing assay across various E:T ratios and the non-infected (0% ENTER+) tumor group for the training center killing assay across various mixture ratios of ENTER+ and ENTER- tumor cells.

### 3D Spheroid Assay

Spheroids were constructed using the protocol described in Gupta et al. (2020). In brief, a magnetic matrix system (Celerite Labs, Canada) was combined with µ-Plate 96 Well Square plates to enable uniform spheroid manufacture. A cell suspension prepared in RPMI supplemented with 10% FBS, 1% P/S, and 25 mM Gadovist® was dispensed into each well. The setup was incubated overnight at 37 °C to allow spheroid formation.

To evaluate ‘ENTER’ targeting infection and the anti-tumor activity of synNotch CAR-T cells within the 3D tumor spheroid model, live-cell imaging was carried out using the Incucyte® S3 system (SARTORIUS) and the ECLIPSE-Ti2 inverted microscope (Nikon). Image data was subsequently processed and analyzed using ImageJ and Incucyte® Basic Analysis Software.

### Focused Ultrasound (FUS) System

The Focused Ultrasound (FUS) system equipped with a real-time temperature control feedback loop was utilized for conducting hyperthermia experiments. A custom-made 1.1-MHz single element FUS transducer was fabricated in-house using a pre-focused modified PZT material (DL-47, Del Piezo Specialties), with specific dimensions (diameter: 70mm, radius of curvature: 65mm) and a 20mm hole in the center. A 3D-printed coupling cone (length: 65mm), designed to hold degassed water along the acoustic path with a 4mm diameter opening at the tip, was attached to the transducer to facilitate the transmission of ultrasound waves and to guide the focus. The opening at the tip of the coupling-cone was sealed with an acoustically transparent thin-film (Chemplex, 100) to form a watertight reservoir for acoustic coupling. Deionized water was degassed using a vacuum to remove air bubbles and ensure optimal acoustic transmission. The transducer was powered and controlled with pulsed sine waves from a function generator (Sanford Research System, SG386) and a 50dB power amplifier (E&I, 325LA).

To conduct FUS stimulation for *in vivo* studies, mice were anesthetized and placed on a heating pad (Auber Instruments, WSD-30B), set to 37°C to maintain body temperature. A needle-type thermocouple (Physitemp Instruments, MT-29/2HT) connected to a thermometer (Omega, HH806AU) was inserted into the heating site to precisely monitor the local tissue temperature. Acoustic gel was applied topically to the heating site. The FUS transducer was positioned over the targeted heating site, touching the acoustic gel. To maintain a focal temperature of approximately 43 °C, the output power supplied to the FUS transducer by the function generator was regulated using a proportional-integral-derivative (PID) controller receiving real-time temperature measurements from the needle-type thermocouple.

### Animals

Animal experiments were performed as defined by Protocol 21479, approved by the USC Institutional Animal Care and Use Committee (IACUC). All researchers involved in this study complied with animal-use guidelines and ethical regulations. 6-8 weeks old male NOD scid gamma (NSG) mice, purchased from Jackson Laboratory, were used in the study.

### In Vivo Tumor Models and FUS Stimulation

For determining the targeting specificity of PSMA ENTER in vivo, 4 mice were subcutaneously inoculated with 2M Rluc+ NALM6 in the left hindlimb and 2M PSMA+ Rluc+ NALM6 in the right hindlimb. 11 days after tumor inoculation, 120ul of PSMA ENTER (2.5E8 IFU/ml) carrying constitutive promoter-driven firefly luciferase (Fluc) were injected intraperitoneally into mice. PSMA ENTER signal is then monitored over time via bioluminescence imaging.

For evaluating in vivo killing efficacy using a local delivery model, Fluc+ LNCaP cells were resuspended in 50 ul of cold RPMI per mouse. Fluc+ LNCaP suspension is then mixed with Matrigel (Corning, 354248) in a 1:1 volume ratio, following the manufacturer’s protocol. The Fluc+ LNCaP cell-Matrigel mixture is then injected subcutaneously on the hindlimb of NSG mouse using a 28-gauge needle (BD, 329410). 10 days after tumor inoculation, 50ul of PSMA ENTER (5.3E8 IFU/mL) carrying FUS-inducible promoter-driven truncated CD19 (tCD19) was injected intratumorally into mice. 4 days after PSMA ENTER injection, 2.5M of anti-CD19 synNotch PSMA CAR-T cell was injected intratumorally. 3 rounds of FUS (43°C for 15 minutes) were applied to the tumor site every other day, with the first round of FUS stimulation applied right before T cell injection. Tumor growth was monitored over time via bioluminescence signal.

For evaluating in vivo killing efficacy using a systemic model, Fluc+ LNCaP cells were resuspended in 50 ul of cold RPMI per mouse. Fluc+ LNCaP suspension is then mixed with Matrigel (Corning, 354248) in a 1:1 volume ratio, following the manufacturer’s protocol. The Fluc+ LNCaP cell-Matrigel mixture is then injected subcutaneously on the hindlimb of NSG mouse using a 28-gauge needle (BD, 329410). 10 days after tumor inoculation, 200ul (maximum allowable injection volume) of PSMA ENTER (9.3E8 IFU/mL) carrying FUS-inducible promoter-driven truncated CD19 (tCD19) was injected intraperitoneally into mice. 5 days after PSMA ENTER injection, 10M of anti-CD19 synNotch PSMA CAR-T cell was injected through the tail vein. 3 rounds of FUS (43°C for 15 minutes) were applied to the tumor site every other day, with the first round of FUS beginning 2 days after T cell injection. Tumor growth was monitor over time caliper measurements and bioluminescence signals. At the end of the study, mice were sacrificed, tumor and blood were collected for T cell proliferation and subtype analyses.

### In Vivo Bioluminescence Imaging

Fluc signal was monitored over time using IVIS (PerkinElmer, Lumina LT Series III) after intraperitoneal D-Luciferin (GoldBio, LUCK-1G) administration. Images with peak signals were analyzed with Living Image software (PerkinElmer). Bioluminescence intensity is quantified based on the integrated reading within a fixed region of interest (ROI) over the tumor.

### Tissue and Blood Sample Collection and Flow Cytometry Analysis

All mice were euthanized according to approved protocol. Tumors were excised from mouse hindlimb. Cells were isolated from tumor tissue via mechanical mincing, enzymatic digestion using 1mg/mL collagenase P (Milipore Sigma, 11213857001) and 50ug/mL DNase I (Milipore Sigma, 10104159001), and filtration through 100um strainers (Falcon, 352360).

Blood samples were collected from mouse eye. Leukocytes were isolated from mouse whole blood by using RBC lysis buffer (eBioscience, 00-4333-57) to remove erythrocytes.

Prepared samples were stained with Brilliant Violet 421 Mouse Anti-Human CD45RA (BD Pharmingen, 562885), APC Mouse Anti-Human CD45RO (BD Pharmingen, 559865), and Brilliant Violet 711 Mouse Anti-Human CD197 (CCR7) (BD Pharmingen, 566602) following the manufacture’s protocol. Our engineered anti-CD19 synNotch PSMA CAR-T cells were detected on flow cytometer (Sony SH800) based on a constitutive mCherry marker within the tissue sample. The FCS data were analyzed using FlowJo software (FlowJo V10).

### Statistical Analyses

Statistical analyses were performed using Prism software (GraphPad). Detailed statistical information for each figure is provided in the corresponding figure captions.

## Data Availability

The main data supporting the results of this study are available within the paper and its Extended Data Information. Other raw data generated during this study are available from the corresponding authors on reasonable request.

## Acknowledgement

B.Y. is supported by the V Scholar Award from the V Foundation, Margaret E. Early Medical Research Trust, the ACS IRG pilot grant from the American Cancer Society, the Pew-Stewart Scholar for Cancer Research Award from the Pew Charitable Trusts and the Alexander and Margaret Stewart Trust, the Conquer Cancer Now Award from the Concern Foundation, and the SRF New Faculty Award from the Scleroderma Research Foundation. This work was also supported in part by grants from National Institutes of Health (NIH) EB029122, GM140929, HL121365, HD107206, and CA262815 to Y. Wang and NIH R35GM165678 to L. Liu. The content is solely the responsibility of the authors and does not necessarily represent the official views of the National Institutes of Health.

Gadovist® was kindly provided by Dr. Rakesh Sahu, Director of Celerite Labs.

## Author Information

J.C., J.H., T.G., L.L., B.Y., and Yi.W. designed research; J.C., X.Y., Yu.W., J.H., T.G., X.D., Y.Z., and Z.Z. performed research; J.C., J.H., Y.Q., Z.W., and T.G. analyzed data; P.H., Y.Q., C.W.Y., Z.Y., M.T., L.Z., Y.H., Z.H. provided experimental materials and methodology guidance; J.C., T.G., X.D., L.L., Yi.W., and B.Y. wrote the manuscript. All authors reviewed the manuscript and have given approval to the final version of the manuscript.

