## Supplementary Figures for "In vivo spatiotemporal reprogramming of solid tumors for targeted CAR-T therapy"

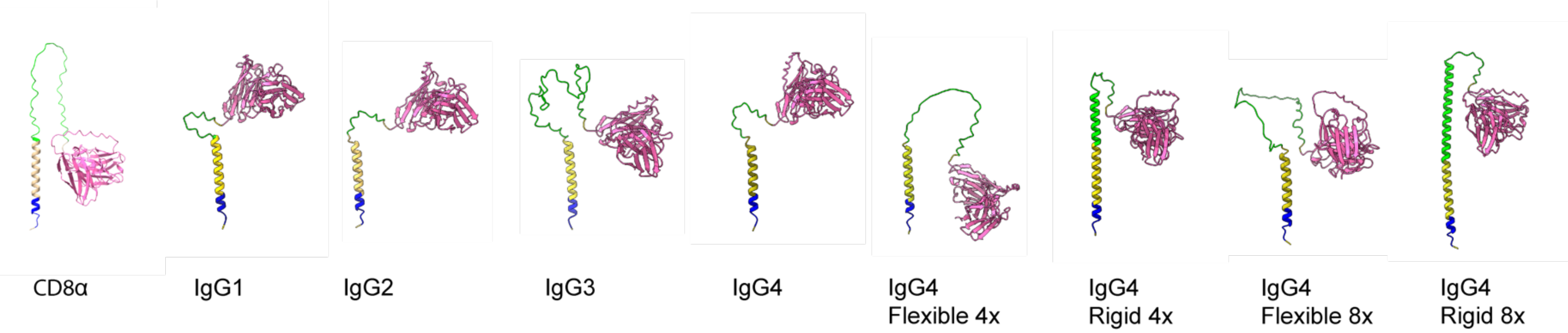


**Supplementary Figure 1** (Corresponds to Figure 1). Representative images showing the structure of each hinge domain (green) used to optimize ENTER targeting specificity. Hinge domain fragments were derived from CD8α, human IgG1, IgG2, IgG3, or IgG4. IgG4-derived hinge domains were further engineered with 4 repeats or 8 repeats of a flexible or rigid linker.

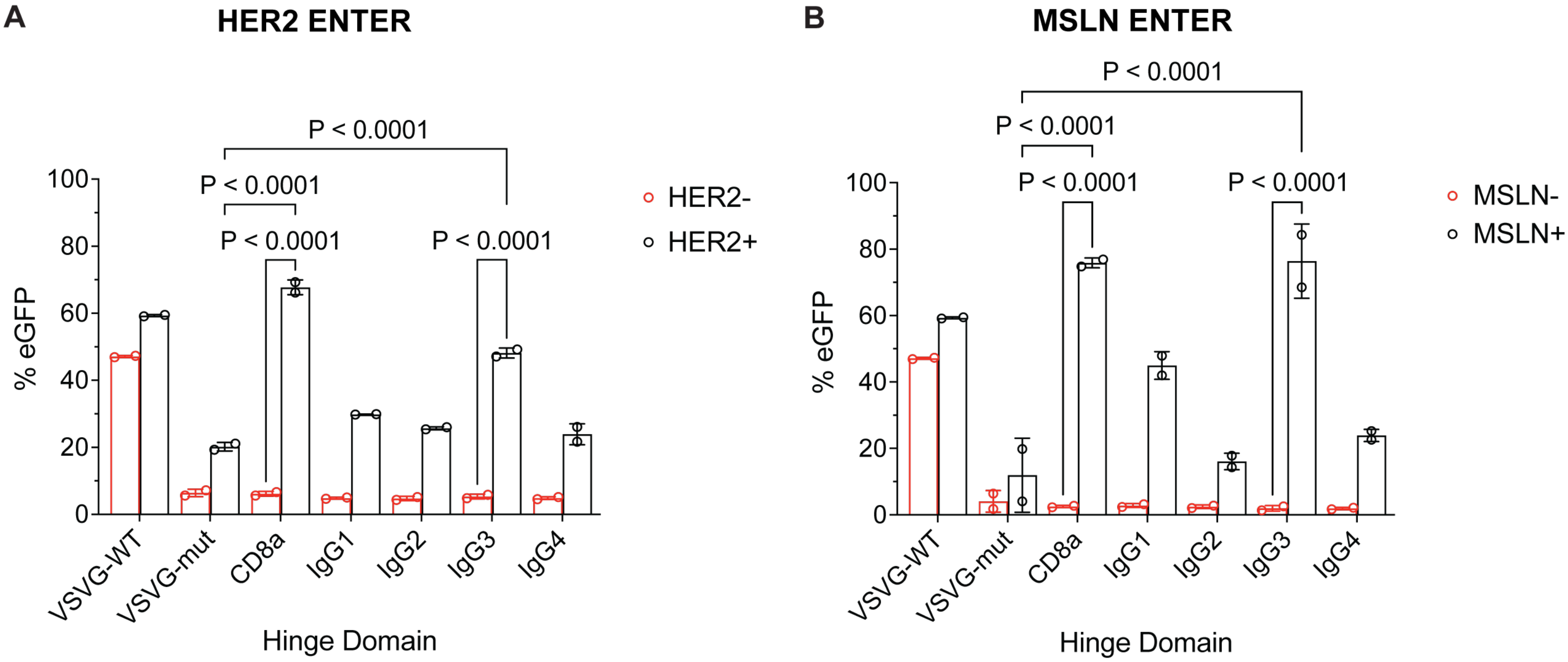


**Supplementary Figure 2** (Corresponds to Figure 1). Flow cytometry data illustrating HER2 ENTER (A) and MSLN ENTER (B) targeting specificity in K-562. Percent of cell population transduced (y-axis) by ENTER with defined hinge domains (x-axis) were measured in K-562 with (red) or without (black) target antigen surface expression. All ENTER display the mutated VSV-G protein on lentiviral surface except the wild-type VSV-G group (VSVG-WT). N = 2. Error bars, Mean ± SD, two-way ANOVA.

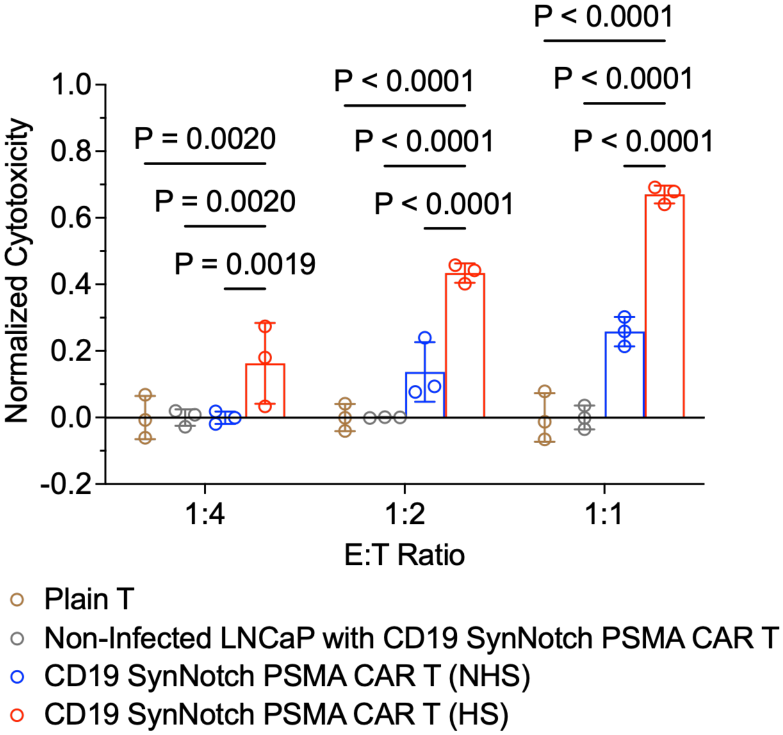


**Supplementary Figure 3** (Corresponds to Figure 2). Quantification of relative number of killed LNCaP tumor cells pre-engineered with heat-inducible tCD19 co-cultured with different T cells and treatments at varying effector-to-tumor (E:T) ratios 48-hours post-heat shock treatment. N = 3 for all groups. Error bars, Mean ± SD, two-way ANOVA.

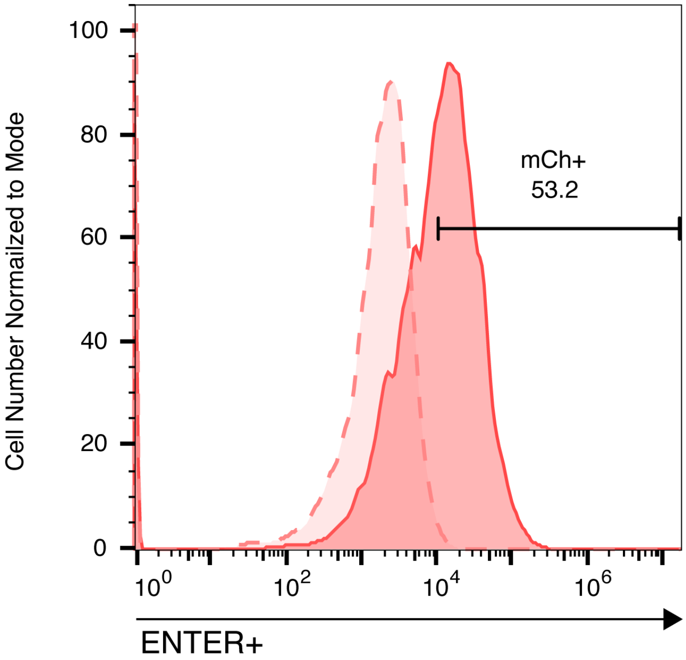


**Supplementary Figure 4** (Corresponds to Figure 2). Quantification of the percent of LNCaP cell population infected with PSMA ENTER in synNotch CAR-T cell killing assay in Figure 2B.

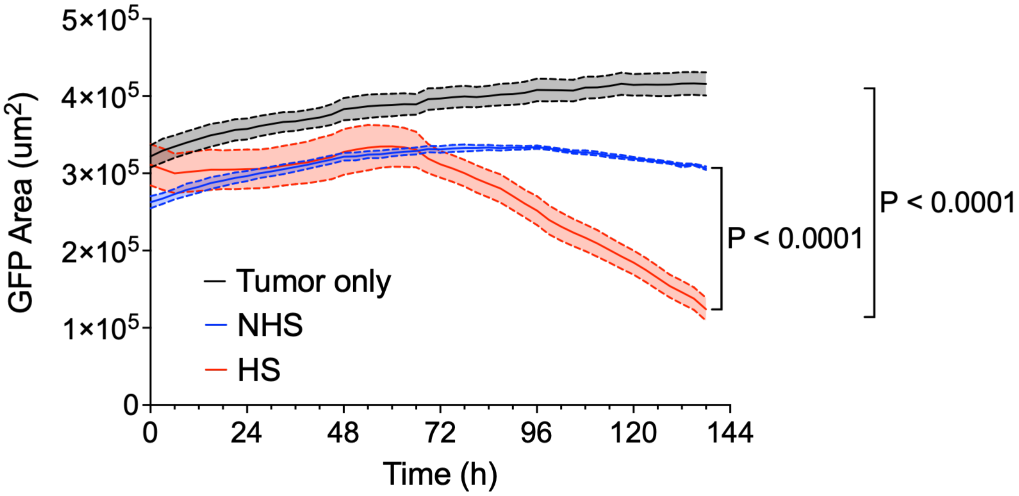


**Supplementary Figure 5** (Corresponding to Figure 3). Quantification of the spheroid total live area in the representative images shown in Figure 3F, based on GFP fluorescence. From top to bottom, N = 3 for no treatment group and ENTER+/T+/HS- group, N = 5 for BEACON (ENTER+/T+/HS+) group. Error bars, mean ± SEM, two-way ANOVA.

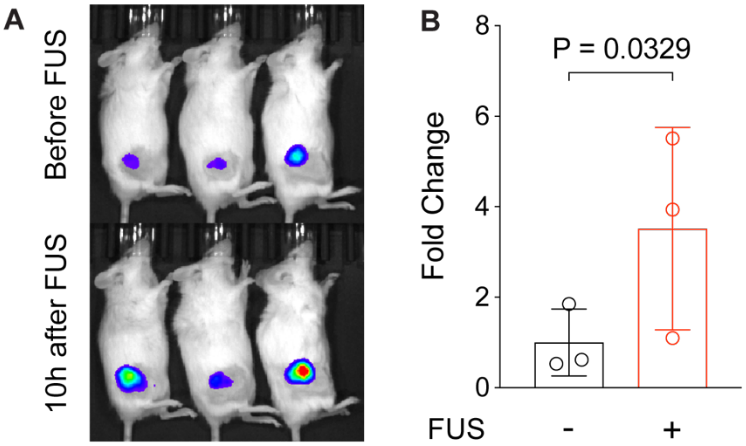


**Supplementary Figure 6** (Corresponding to Figure 4). FUS inducibility of in NSG mice. Mice are subcutaneously inoculated with pre-engineered LNCaP tumor cells carrying FUS-inducible firefly luciferase. 21 days after tumor inoculation, tumor were stimulated once with FUS at 43°C for 15 minutes. Representative bioluminescence images (A) and quantification of firefly luciferase (B) before and 10 hours after FUS stimulation. N = 3. Error bars, mean ± SEM, nonparametric t-test.

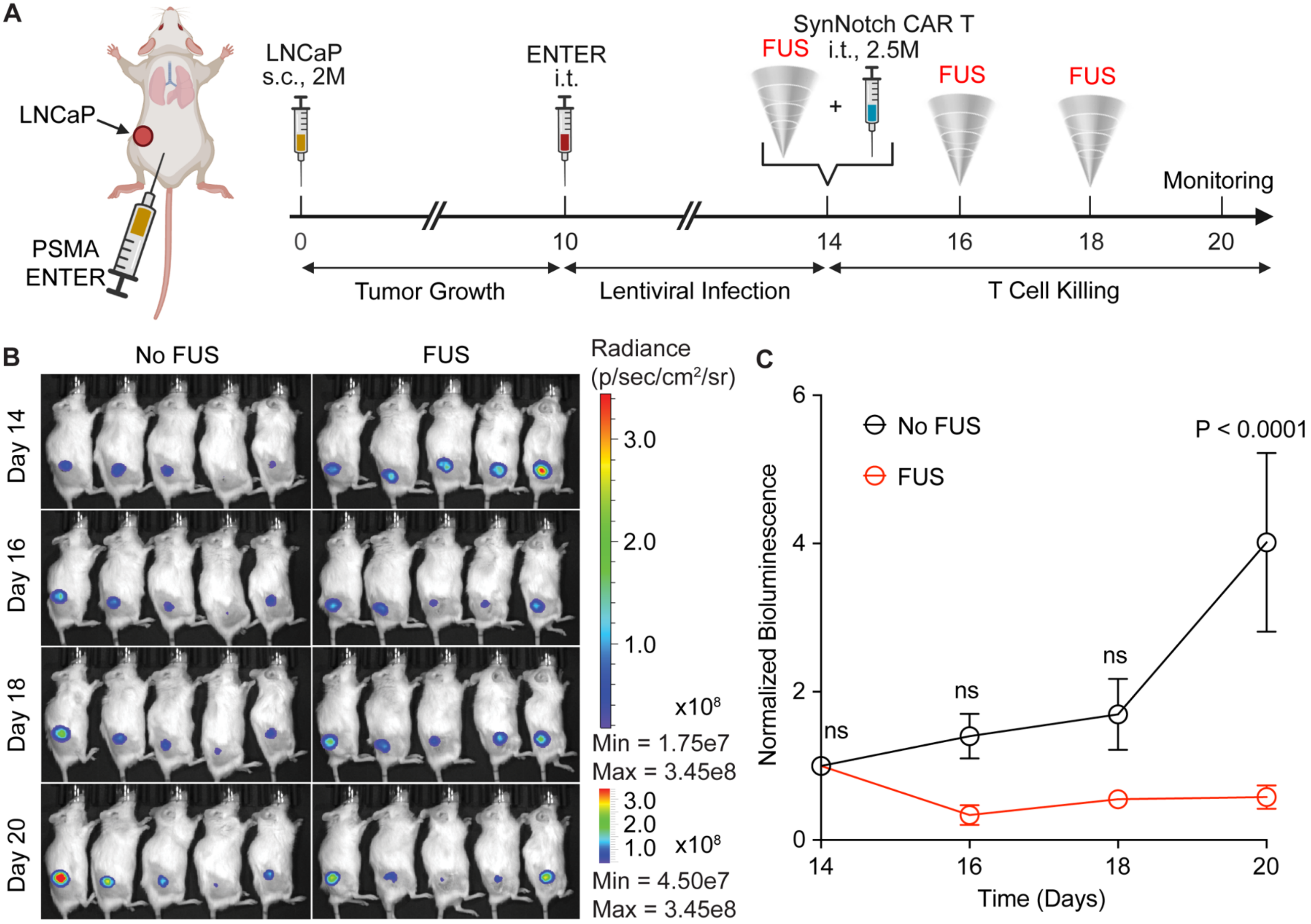



**Supplementary Figure 7** (Corresponds to Figure 4). (A) Experimental schematic and timeline for BEACON killing efficacy of PSMA ENTER treated NSG mice. LNCaP expressing firefly luciferase were subcutaneously engrafted into NSG mice, followed by intratumoral administration of PSMA ENTER carrying FUS-inducible tCD19, intratumoral injection of anti-CD19 synNotch PSMA CAR-T cells, and localized FUS stimulation at the tumor site to assess *in vivo* killing efficacy. FUS stimulations were performed directly at the tumor site at 43°C for 15 minutes. (B-C) Tumor growth in the local delivery prostate cancer model measured by bioluminescence imaging (C), and its representative images (B) for NSG mice in different treatment groups. N=5. Error bars, mean ± SEM, two-way ANOVA.

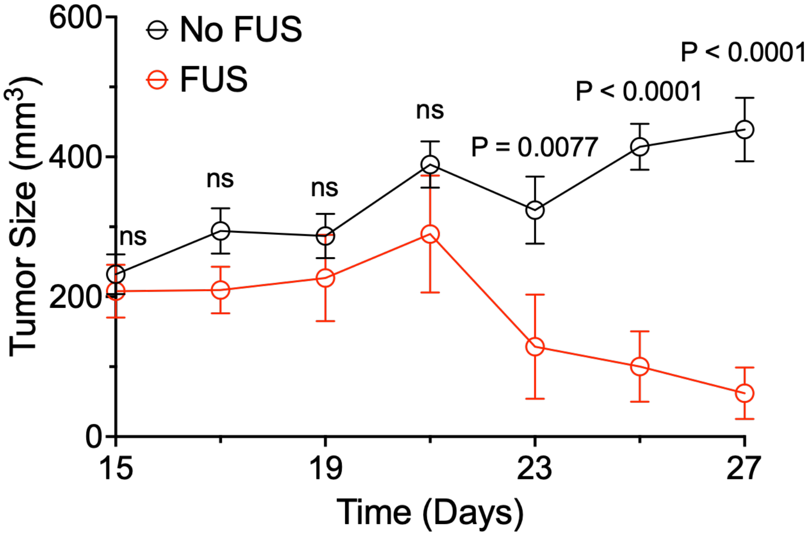



**Supplementary Figure 8** (Corresponding to Figure 4G). Caliper measurements monitoring tumor growth of the systemic delivery prostate cancer model in NSG mice in different treatment groups. N=5. Error bars, mean ± SEM, two-way ANOVA.

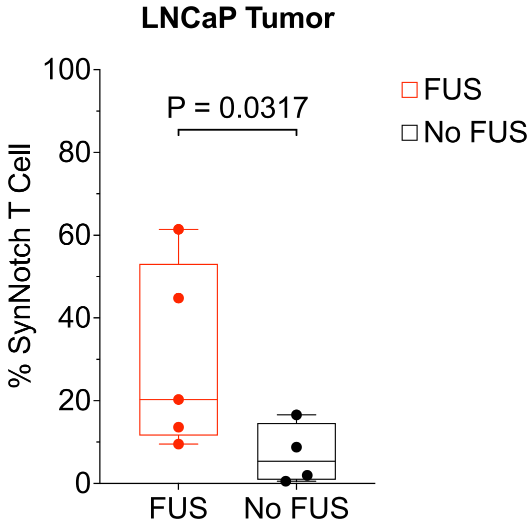


**Supplementary Figure 9** (Corresponding to Figure 4). The percentage of synNotch CAR-T cells present in LNCaP tumor in mice at survival endpoint. N=5 for FUS group and N=4 for no FUS group. Error lines, mean ± SD, nonparametric t-test.

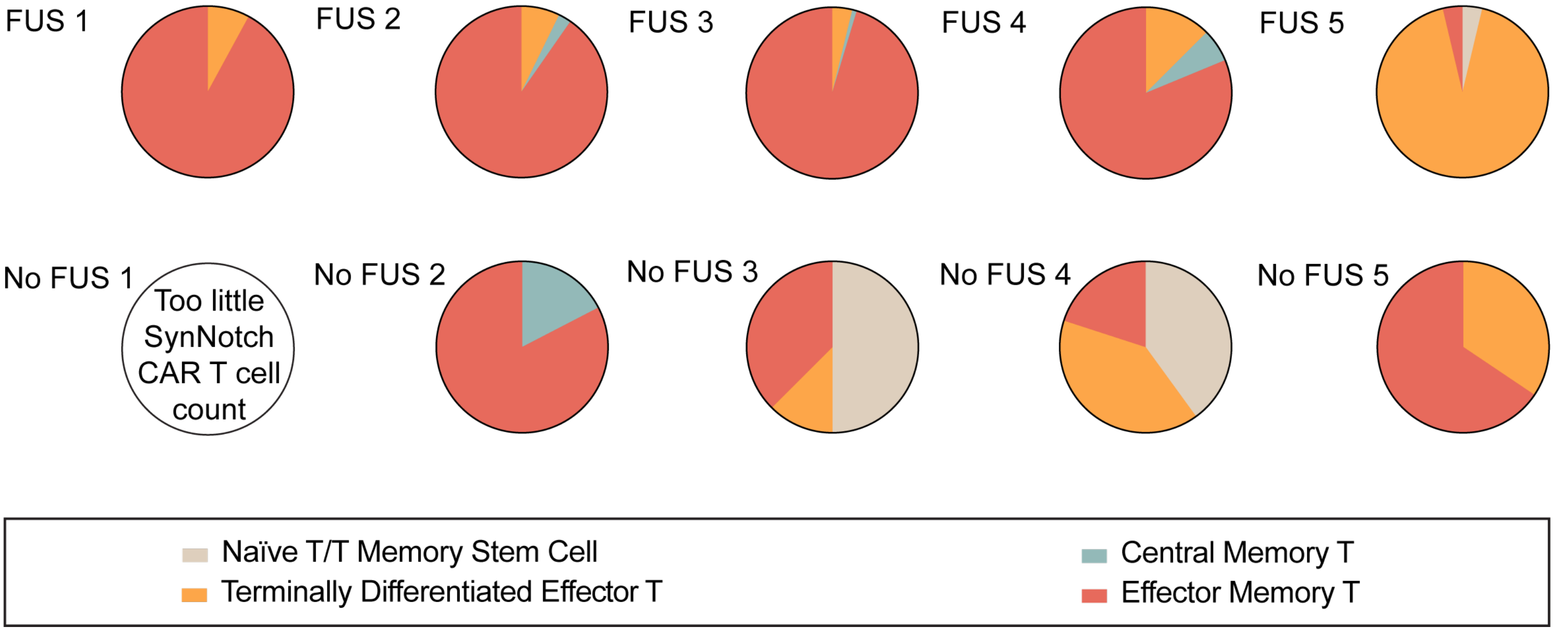


**Supplementary Figure 10** (Corresponding to Figure 4). T cell phenotype distribution of synNotch CAR-T cells isolated from LNCaP tumors in NSG mice at survival endpoint. FUS group mouse 5 T cell phenotype distribution in tumor is an outlier, as it achieved complete tumor clearance before the third FUS stimulation.

**Supplementary Videos 1-3** (Corresponding to Figure 3). Timelapse videos of synNotch CAR-T cell killing of LNCaP spheroids in each experiment group in Figure 3F.
